# Host-directed CFTR therapy remodels epithelial host responses and control of persistent bacterial infection

**DOI:** 10.64898/2026.12.14.773898

**Authors:** Ashlesha Chaubal, Matthew A. Greenwald, Hong Dang, Deborah M. Cholon, Pierangelo Nitzkowski, Wanda K. O’Neal, Matthew C. Wolfgang, Martina Gentzsch

## Abstract

Cystic fibrosis (CF) is caused by mutations in the CF transmembrane conductance regulator (*CFTR*) gene, leading to impaired epithelial ion transport and severe lung disease. Chronic and recurrent bacterial infection, particularly by *Pseudomonas aeruginosa* (*Pa*), remains the leading cause of respiratory failure in people with CF. Highly effective modulator therapies (HEMTs), including elexacaftor/tezacaftor/ivacaftor (ETI), restore deficient CFTR protein activity, improve lung function, and reduce airway pathogen burden and inflammation. However, the reciprocal host-microbe-drug interactions that shape epithelial response and pathogen reduction remain poorly understood. To address this, we developed a primary human airway epithelial co-culture model that sustains persistent apical *Pa* infection for 72 h while preserving epithelial integrity and enabling ETI intervention after bacterial colonization is established. In this system, ETI selectively reduced *Pa* burden in CF cultures, with no comparable reduction in non-CF epithelia. Conditioned basolateral media experiments further showed that infection and ETI remodel epithelial secretions in a genotype-dependent manner that alters *Pa* growth. Transcriptomic and proteomic profiling revealed that persistent infection was the dominant driver of epithelial remodeling, while ETI induced more selective, context-dependent changes in metabolic, repair, host-defense, and secretory programs. Together, these findings support a model in which CFTR modulator rescue reshapes the infected CF epithelial niche, reducing permissiveness for persistent *Pa* without fully normalizing infection-associated epithelial dysfunction.

## INTRODUCTION

Cystic fibrosis (CF) is a recessive, life-shortening genetic disease afflicting over 100,000 people worldwide.[1] CF is characterized by mutations in the CF transmembrane conductance regulator (*CFTR*) gene, which encodes a ligand-gated anion channel that is primarily involved in chloride (Cl^-^) and bicarbonate (HCO_3_^-^) ion transport across apical epithelial membranes.[2–4] In airway epithelia, impairment or complete loss of CFTR function results in the accumulation of a sticky, tenacious mucus and impaired mucociliary clearance (MCC).[5–9] Stagnant mucus generates a niche for microbial colonization and chronic infection. *Pseudomonas aeruginosa (Pa)* is one of the most problematic opportunistic pathogens causing chronic and recurrent infections in people with CF (pwCF), leading to persistent, unproductive host inflammation, progressive lung damage, deterioration of pulmonary function, and respiratory failure.[10–13]

The advent of highly effective modulator therapies (HEMTs), which demonstrate marked improvement in lung function (ppFEV1), decrease airway inflammation, and reduce pulmonary exacerbations ushered in a new era of clinical benefits in a large fraction of the CF population (>90%).[14, 15] The triple combination HEMT, Trikafta/Kaftrio (ETI), which is composed of two protein folding and trafficking correctors, elexacaftor (E) and tezacaftor (T), and one ion gating potentiator, ivacaftor (I), has proven to be efficacious for pwCF carrying at least one F508del mutation and has now been expanded to all pwCF that produce CFTR protein.[16–18]

Beyond the well-characterized restoration of CFTR-dependent ion transport, studies have shown that ETI exerts broad pleiotropic effects on cellular homeostasis and host defense. Recent longitudinal transcriptomic studies comparing upper airway samples pre- and post-ETI initiation showed improved epithelial remodeling, partial restoration of cellular homeostasis and reduction in the proinflammatory phenotype in response to ETI in CF cohorts.[19, 20] ETI has also been shown to change mucosal metal levels, accelerate wound repair, normalize calcium homeostasis, and influence the airway mucus metabolome.[21–24] Clinical and microbiological studies consistently show that HEMT reduces sputum bacterial density, soon after therapy initiation.[25–27] However, complete eradication of established chronic infections is uncommon, with most pwCF persistently colonized at lower burdens with CF-adapted bacterial strains.[28–30] Thus as HEMTs reshape the CF airway milieu, it has become increasingly important to understand how pathogen behavior intersects with host epithelial responses to these treatments. Accurately modeling the dynamic interplay between bacterial pathogens and CFTR rescue in physiologically relevant systems will be critical for defining the mechanisms of therapeutic rescue, developing new therapeutic strategies aimed at eradication of chronic lung infections, and guiding the future management of CF lung disease in the post-modulator era.

In vitro mechanistic studies with *Pa* co-culture infection are difficult to model in human bronchial epithelial (HBE) closed-culture systems because *Pa* overgrowth and cytotoxicity typically destabilize the epithelial barrier within several hours.[31] As a result, many systems rely on short, acute infection windows, inactivated bacteria, or cell-free bacterial products; these approaches are useful but can miss key features of persistent host-microbe-drug interactions, including biofilm-like growth, metabolic adaptation, epithelial remodeling, and drug responses that emerge only when sustained infection is already established.[32–35] Here, we introduce an enhanced bacteria-epithelia co-culture model that maintains a metabolically active, apically restrained, *Pa* infection and epithelial culture integrity for 72 h in primary HBE cultures from CF and non-CF donors. Using this model, we ask how CFTR modulator rescue changes the infected epithelial niche and alters bacterial persistence. We observed a significant reduction in bacterial burden exclusively in ETI-treated CF cultures, with no corresponding reduction in non-CF ETI-treated cultures. Our omics data suggest that the effects of ETI extend beyond restoration of ion transport and that host genotype, infection, and ETI define distinct transcriptional and epithelial secretory states. Together, these findings frame CFTR modulator therapy as a host-directed perturbation that reshapes host-microbe interactions during persistent bacterial infection.

## RESULTS

### A persistent host-microbe co-culture model enables ETI intervention during established *Pa* infection

Modeling chronic *Pa* lung infection in vitro is constrained by the rapid cytotoxicity of *Pa* in closed epithelial culture systems, which typically limits experimental infection periods to short, acute durations. We previously established a controlled apical infection system permitting prolonged *Pa* co-culture for 24 h.[31] Building on this platform, we developed a model that sustains apical infection with viable bacteria for 72 h while preserving epithelial viability and tissue barrier integrity (**Figure 1A and B**, Supplemental Figure 1). This configuration creates a controlled host-microbe-drug platform in which live bacteria, differentiated primary airway epithelium, and ETI intervention can be studied together over a time frame sufficient to capture epithelial remodeling rather than only acute injury.

**Figure 1.**
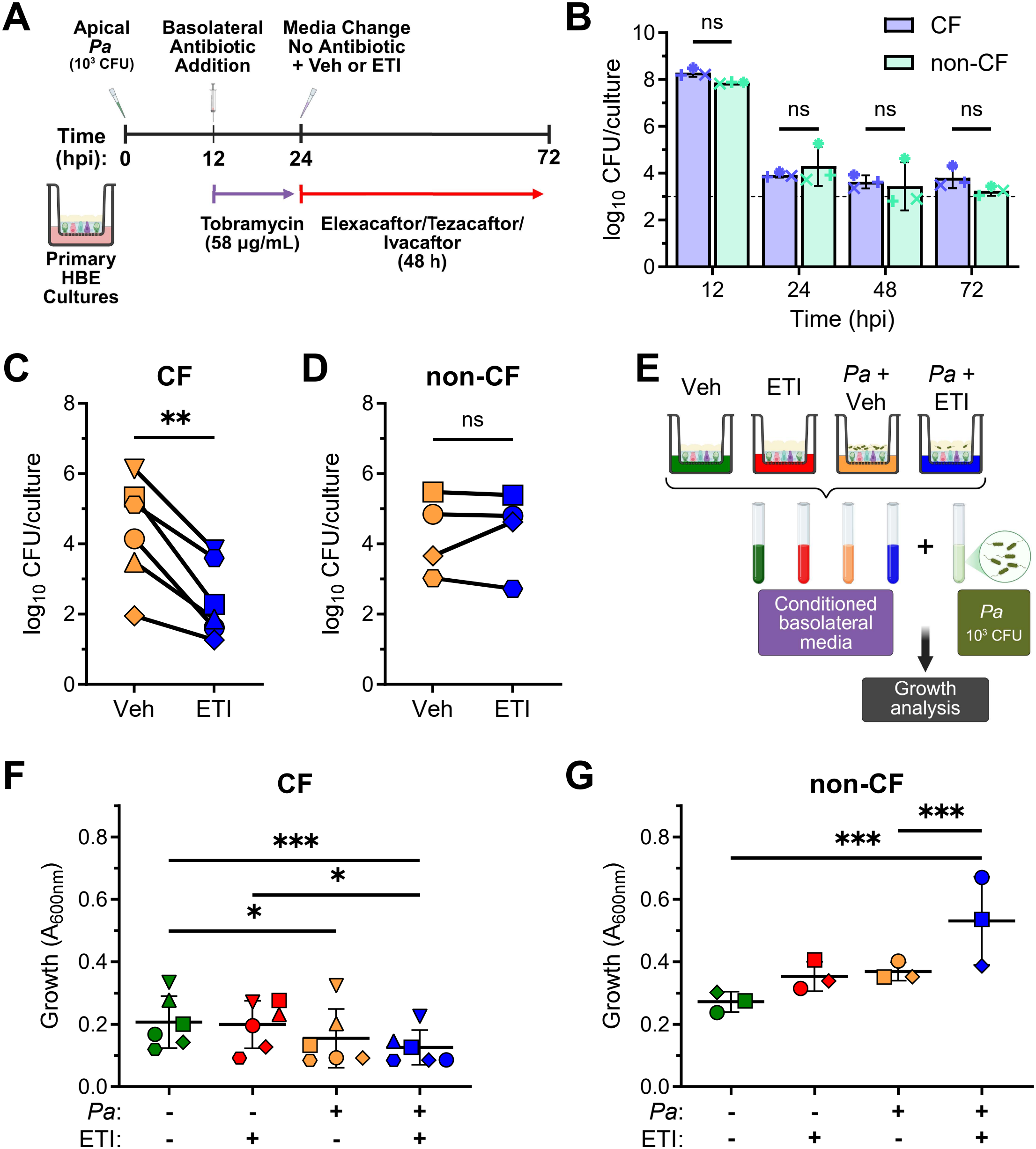
A persistent host-microbe-drug intervention platform reveals host-dependent ETI effects on bacterial burden and epithelial niche permissiveness. A) Experimental schematic of the 72 h *Pa*-primary HBE co-culture model with ETI intervention. B) Apical mPAO1 burden over time in untreated CF and non-CF HBE cultures. N = 3 donors / genotype, n = 3 cultures / donor. Horizontal dashed line indicates bacterial inoculum (10^3^ CFU/culture). C and D) Donor paired apical *Pa* burden at 72 h in cultures treated with vehicle or ETI from C) CF (N = 6) and D) non-CF (N = 4) donors (n ≥ 3 per donor; limit of detection = 2 CFU/culture). Statistical significance was determined by two-tailed paired Student’s *t*-test. E) Conditioned media assay schematic. Sterile conditioned basolateral media from F) CF and G) non-CF cultures were inoculated with mPAO1, and bacterial growth was assessed after 18 h. Differences in bacterial growth between conditions were assessed by linear mixed-effect model with donor as random effect and Tukey correction for multiple comparisons. All plots are presented as mean ± SD with individual symbols denoting the mean measurement for a unique donor. ns = not significant; \**p*≤0.05; \*\**p*≤0.01; \*\*\**p*≤0.001.

To better recapitulate the CF airway milieu and establish niches permissive for bacterial persistence, mucus was allowed to accumulate on fully differentiated air-liquid interface (ALI) primary HBE cultures for at least 7 days prior to infection.[36] *Pa* reference strain mPAO1 was applied apically (10^3^ CFU/culture at time 0). At 12 hours post infection (hpi), tobramycin was administered basolaterally to restrain bacterial overgrowth and preserve barrier integrity (**Figure 1A and B**, Supplemental Figure 1). At 24 hpi, tobramycin was removed and cultures were treated with vehicle (DMSO) or ETI for 48 h in the presence or absence of established *Pa* infection. Apical bacteria were quantified and at 72 hpi epithelial responses were assessed in CF (homozygous F508del) and non-CF (healthy control) bronchial epithelia. Restoration of CFTR function following ETI exposure was verified by measuring transepithelial ion transport in Ussing chambers, with ETI-treated CF cultures showing increased forskolin-stimulated short-circuit current and inhibition by CFTR inhibitor-172 (Supplemental Figure 2).

### ETI reduces bacterial persistence and alters epithelial niche permissiveness in a host-dependent manner

Clinical studies have consistently shown a reduced airway bacterial burden but not complete eradication of classical CF pathogens, following initiation of ETI therapy.[37, 38] To assess whether this important clinical outcome was preserved, we quantified *Pa* burden recovered from apical washings 72 hpi, corresponding to 48 h of ETI intervention. ETI treatment of infected CF airway cultures resulted in an average ∼2-log reduction in bacterial burden compared to donor-matched, vehicle-treated controls (**Figure 1C**). In contrast, ETI exposure did not significantly alter apical *Pa* burden in similarly infected and treated non-CF cultures (**Figure 1D**). This CF-specific reduction supports the view that ETI does not exert direct antibacterial effects against *Pa.*[31] Instead, ETI selectively shifts the infected CF epithelial environment toward reduced permissiveness for *Pa* persistence.

To determine whether reduced *Pa* burden in CF cultures following CFTR correction was associated with altered epithelial-derived secreted factors, *Pa* was cultured in conditioned basolateral media collected at 72 hpi as the sole growth substrate (**Figure 1E**). Growth of *Pa* in conditioned media from infected, ETI-treated CF cultures was reduced ∼2-fold relative to media from uninfected, vehicle-treated CF cultures. This reduction was driven primarily by infection status, with conditioned media from infected CF cultures exhibiting significantly reduced Pa growth, independent of ETI treatment. However, conditioned media from ETI-treated CF cultures showed a modest, non-significant reduction in *Pa* growth compared with vehicle-treated controls (**Figure 1F**). In contrast, conditioned media from non-CF cultures showed the opposite trend, with infected, ETI-treated samples supporting a ∼2-fold increase in *Pa* density relative to uninfected, vehicle controls (**Figure 1G**). This divergent response indicates that infection and ETI remodel epithelial basolateral secretions in a genotype-dependent manner that can alter bacterial growth behavior.

### Persistent infection and ETI define distinct epithelial transcriptional states

We conducted bulk mRNA sequencing on CF primary HBE cultures exposed to *Pa* and ETI as described above (**Figure 1A**, Supplemental Table 1A). Principal component analysis demonstrated segregation of CF samples corresponding to experimental conditions (**Figure 2A**). Hierarchical clustering of differentially expressed genes demonstrated patterns of upregulated (clusters 1, 4, and 5) and downregulated (clusters 2 and 3) genes, predominantly in response to bacterial infection, while also identifying a distinct ETI-responsive upregulated gene cluster (cluster 6) (**Figure 2B**, Supplemental Table 1B). Using a cutoff threshold of average log_2_expression > 0, |log_2_FC| ≥ 1, and adjusted *p*-value ≤ 0.05, we identified 386 differentially expressed protein-coding genes (DEGs) upon *Pa* infection alone. (**Figure 2C**, Supplemental Table 1C). Infection-associated gene expression changes were minimally altered by ETI intervention, primarily reflecting differences in expression magnitude and statistical significance. These findings indicate that the overall transcriptional response to infection remained largely conserved following ETI intervention (**Figure 2D**, Supplemental Figure 3A, and Supplemental Tables 1C and 1D). Infection-associated differential expression was characterized by epithelial hypoxia, interferon signaling, tissue remodeling (MMP9, VEGFA), IL-1/IL-6/TNF/NF-κB-associated inflammatory activation, neutrophil chemokines, oxidative stress, and antimicrobial defense (**Figure 2C-E**, Supplemental Table 1E).

**Figure 2.**
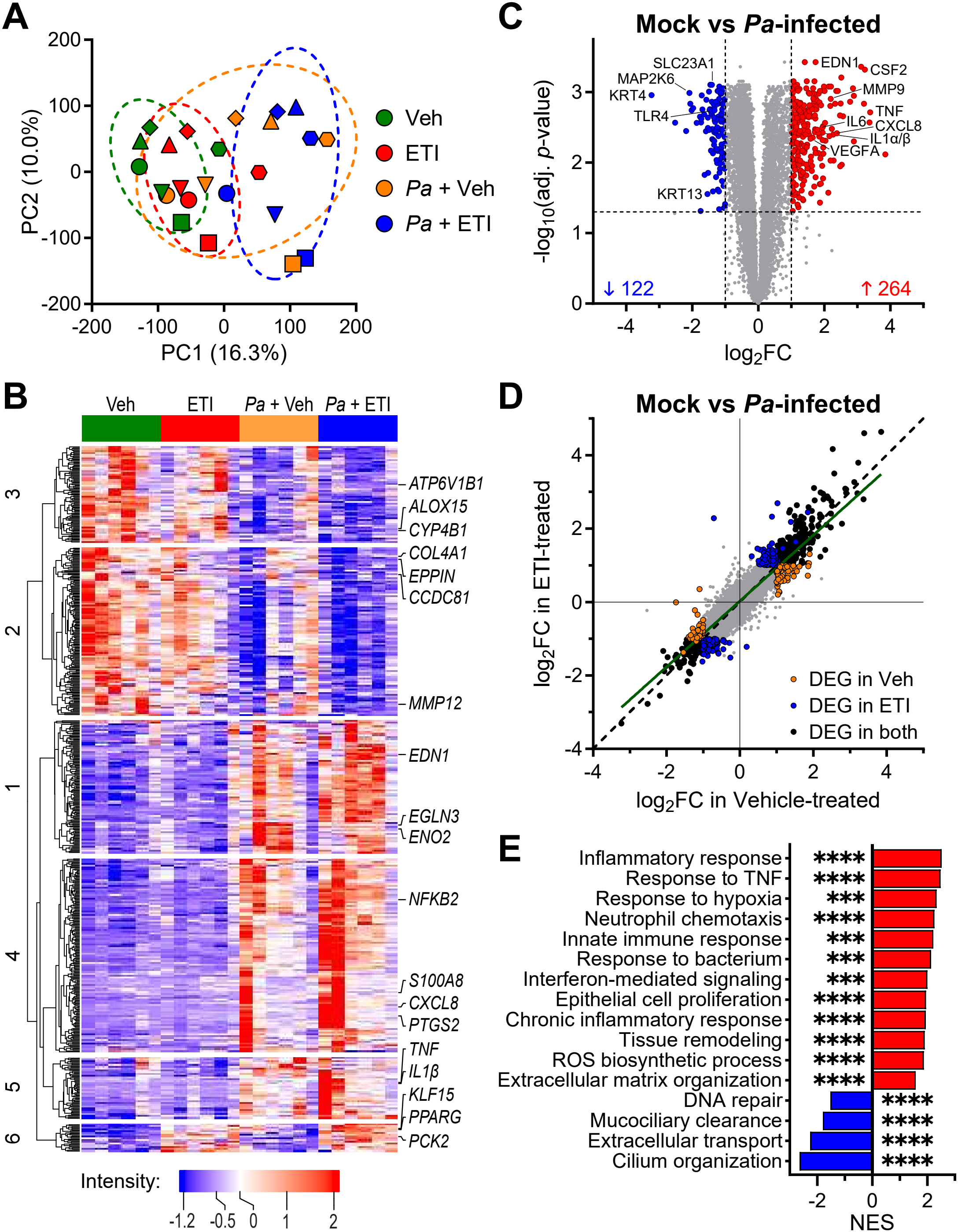
Epithelial transcriptional states induced by persistent bacterial infection and ETI treatment in primary CF HBE cultures. **A)** PCA of bulk-mRNA transcriptomics across bacterial infection and ETI treatment in CF cells (N = 6 donors). **B)** Heatmap of significant differentially expressed genes clustered by response pattern. **C)** Volcano plot of infection-induced protein-coding DEGs in vehicle-treated CF cultures. Significant upregulated (red) and downregulated (blue) protein-coding genes are highlighted. **D)** Scatter plot of log_2_FC in gene expression by infection in ETI-treated versus vehicle-treated cultures. DEGs are indicated. Dark green line indicates the linear regression fit between conditions. **E)** GSEA of selected GO term pathways altered by *Pa* infection in vehicle-treated CF cultures. \*\*\**p*≤0.001; \*\*\*\**p*≤0.0001.

Analysis of DEGs in response to ETI treatment alone demonstrated modest transcriptional remodeling in CF epithelia, with 27 upregulated and 16 downregulated DEGs (**Figure 3A**, **Table 1**, and Supplemental Table 2A). Several ETI-induced DEGs suggest a shift toward a restorative epithelial state including upregulation of KLF15, a transcription factor involved in regulation of inflammation and metabolism.[39, 40] KLF15 has also been reported to reduce cell proliferation and extracellular matrix (ECM) accumulation by inhibiting ER stress in an in vitro pulmonary fibrosis model.[41] Further, we observed increased expression of PPARGC1A and CHCHD10, which regulate mitochondrial structure and function, as well as MERTK, and ADM2, genes associated with cellular homeostasis.[42–45] In addition, several leading-edge genes associated with innate immune response pathways were significantly, albeit modestly, upregulated (**Figure 3A**, purple triangles; Supplemental Table 2B). We also observed reduced expression of remodeling associated genes including MMP12, MEP1A, SULF1.[46–48] Thus, our data suggests that CFTR rescue post-ETI treatment induces a limited transcriptional program that potentially shifts the chronically stressed epithelium to a more homeostatic phenotype.

**Figure 3.**
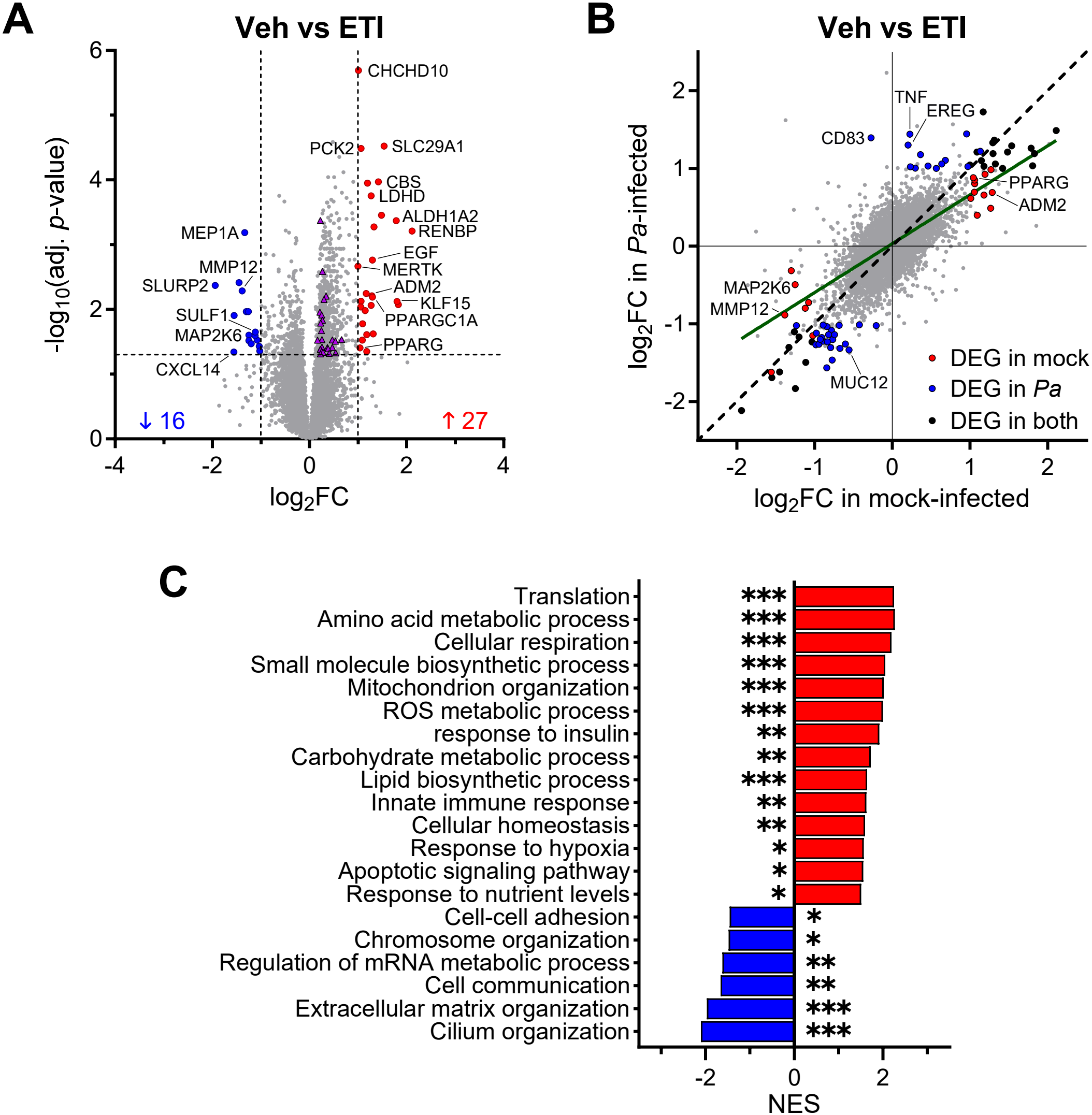
Impact of ETI treatment on primary CF cell host gene expression. **A)** Volcano plot of ETI-inducted DEGs in uninfected cultures. Significant DEGs are highlighted in red (upregulated) and blue (downregulated). Selected immune-associated leading-edge genes that are modestly upregulated (adjusted *p*-value ≤ 0.05 and log_2_FC < 1) are indicated by purple triangles. **B)** Correlation of ETI-induced gene expression changes in uninfected and *Pa*-infected HBE cultures. Dark green line indicates the overall linear trend estimated by simple linear regression. **C)** GSEA of select biological pathways impacted by ETI in uninfected CF cultures. \**p*≤0.05; \*\**p*≤0.01; \*\*\**p*≤0.001.

**Table 1:** Protein-coding DEGs in response to ETI treatment.

| **Symbol** | **Gene Name** | **Log<sub>2</sub>FC** | **Adj. *p*-value** |
|---|---|---|---|
| CHCHD10 | Coiled-coil-helix-coiled-coil-helix domain containing 10 | 1.010 | 2.04E-6 |
| SLC29A1 | Solute carrier family 29 member 1 | 1.538 | 3.02E-5 |
| PCK2 | Phosphoenolpyruvate carboxykinase 2, mitochondrial | 1.063 | 3.27E-5 |
| CBS | Cystathionine beta-synthase | 1.421 | 1.07E-4 |
| EIF4EBP3 | Eukaryotic translation initiation factor 4E binding protein 3 | 1.196 | 1.12E-4 |
| LDHD | Lactate dehydrogenase D | 1.271 | 1.76E-4 |
| SLC30A2 | Solute carrier family 30 member 2 | 1.486 | 3.53E-4 |
| ALDH1A2 | Aldehyde dehydrogenase 1 family member A2 | 1.790 | 4.26E-4 |
| PSAT1 | Phosphoserine aminotransferase 1 | 1.329 | 5.32E-4 |
| RENBP | Renin binding protein | 2.112 | 6.15E-4 |
| EGF | Epidermal growth factor | 1.298 | 0.0017 |
| MERTK | MER proto-oncogene, tyrosine kinase | 1.000 | 0.0022 |
| SULT1C2 | Sulfotransferase family 1C member 2 | 1.171 | 0.0057 |
| ADM2 | Adrenomedullin 2 | 1.289 | 0.0062 |
| PPARGC1A | PPARG coactivator 1 alpha | 1.297 | 0.0064 |
| DTX1 | Deltex E3 ubiquitin ligase 1 | 1.062 | 0.0075 |
| KLF15 | KLF transcription factor 15 | 1.807 | 0.0076 |
| HSD17B14 | Hydroxysteroid 17-beta dehydrogenase 14 | 1.831 | 0.0084 |
| IRX6 | Iroquois homeobox 6 | 1.270 | 0.0086 |
| HKDC1 | Hexokinase domain containing 1 | 1.057 | 0.0092 |
| PLA2G4F | Phospholipase A2 group IVF | 1.148 | 0.0104 |
| ATP8A2 | ATPase phospholipid transporting 8A2 | 1.095 | 0.0166 |
| TM6SF1 | Transmembrane 6 superfamily member 1 | 1.316 | 0.0239 |
| SLC2A4 | Solute carrier family 2 member 4 | 1.183 | 0.0246 |
| ASNS | Asparagine synthetase (glutamine-hydrolyzing) | 1.093 | 0.0297 |
| PPARG | Peroxisome proliferator activated receptor gamma | 1.045 | 0.0393 |
| KLHDC7B | Kelch domain containing 7B | 1.180 | 0.0446 |
| MEP1A | Meprin A subunit alpha | -1.330 | 0.0007 |
| HMCN2 | Hemicentin 2 | -1.449 | 0.0039 |
| SLURP2 | Secreted LY6/PLAUR domain containing 2 | -1.940 | 0.0043 |
| MMP12 | Matrix metallopeptidase 12 | -1.382 | 0.0052 |
| SCG3 | Secretogranin III | -1.258 | 0.0108 |
| CILP | Cartilage intermediate layer protein | -1.548 | 0.0124 |
| SULF1 | Sulfatase 1 | -1.110 | 0.0224 |
| MAP2K6 | Mitogen-activated protein kinase 6 | -1.248 | 0.0251 |
| MGAM | Maltase-glucoamylase | -1.118 | 0.0254 |
| CORO2B | Coronin 2B | -1.076 | 0.0297 |
| MYLK3 | Myosin light chain kinase 3 | -1.247 | 0.0304 |
| TNC | Tenascin C | -1.198 | 0.0338 |
| MROH9 | Maestro heat like repeat family member 9 | -1.033 | 0.0372 |
| MSRB3 | Methionine sulfoxide reductase B3 | -1.023 | 0.0440 |
| CXCL14 | C-X-C motif chemokine ligand 14 | -1.556 | 0.0456 |

ETI induced a broadly similar trend in transcriptional response in uninfected and *Pa*-infected CF HBE cultures, with most genes clustering near the identity line, indicating ETI-driven gene expression changes showed the same directionality of change but differed in the magnitude of differential expression in presence of bacterial infection (**Figure 3B**, Supplemental Figure 3B, and Supplemental Tables 2A and C). A subset of genes showed synergistic regulation in infected cultures including EREG, TNF and most predominantly CD83, suggesting that ETI may amplify differential expression of certain inflammation/repair-associated genes during bacterial challenge (**Figure 3B**, Supplemental Figure 3B).

Gene set enrichment analysis revealed a diverse impact of ETI treatment in uninfected CF HBE cultures. We observed upregulation of key biological processes such as translation, cellular respiration, response to hypoxia, and cellular homeostasis in response to ETI (**Figure 3C**, Supplemental Table 2D). Important metabolic pathways, including amino acid metabolic process, small molecule biosynthetic process, carbohydrate metabolic process, and lipid biosynthetic process were also upregulated, whereas extracellular matrix organization, chromatin organization, cell communication, and cilium organization were downregulated. Together, these findings emphasize that ETI not only rescues CFTR deficiency but also influences broader host transcriptional programs relevant to epithelial homeostasis in ways that can be influenced by bacterial infection context.

### Secretome profiling reveals genotype- and infection-dependent host state remodeling

To define proteomic changes associated with genotype, infection, and ETI treatment, we performed proximity extension-based profiling (Olink Reveal; 1,034 analyte panel) on conditioned basolateral media collected 72 hpi (Supplemental Table 3A). Unsupervised dimensionality reduction analysis demonstrated pronounced genotype-dependent segregation, with CF and non-CF cultures occupying distinct regions across all conditions (**Figure 4A**, Supplemental Figure 4). Furthermore, linear mixed effect modeling with unsupervised clustering of significant differentially abundant proteins, further demonstrated genotype-specific differences in both the magnitude and variability of the host secretory response (**Figure 4C**). CF samples displayed a heightened cellular state at baseline, characterized by an overall increase in stress-associated features (**Figure 4C**, Supplemental Table 3B). This altered state persisted across experimental conditions and was further amplified by infection (**Figure 4B and C**; Supplemental Figure 4 and 5A). In contrast, non-CF samples clustered within a relatively compact region of proteomic space and demonstrated comparatively modest responses to infection, consistent with a more controlled secretory phenotype (**Figure 4B-D**, Supplemental Figure 5B).

**Figure 4.**
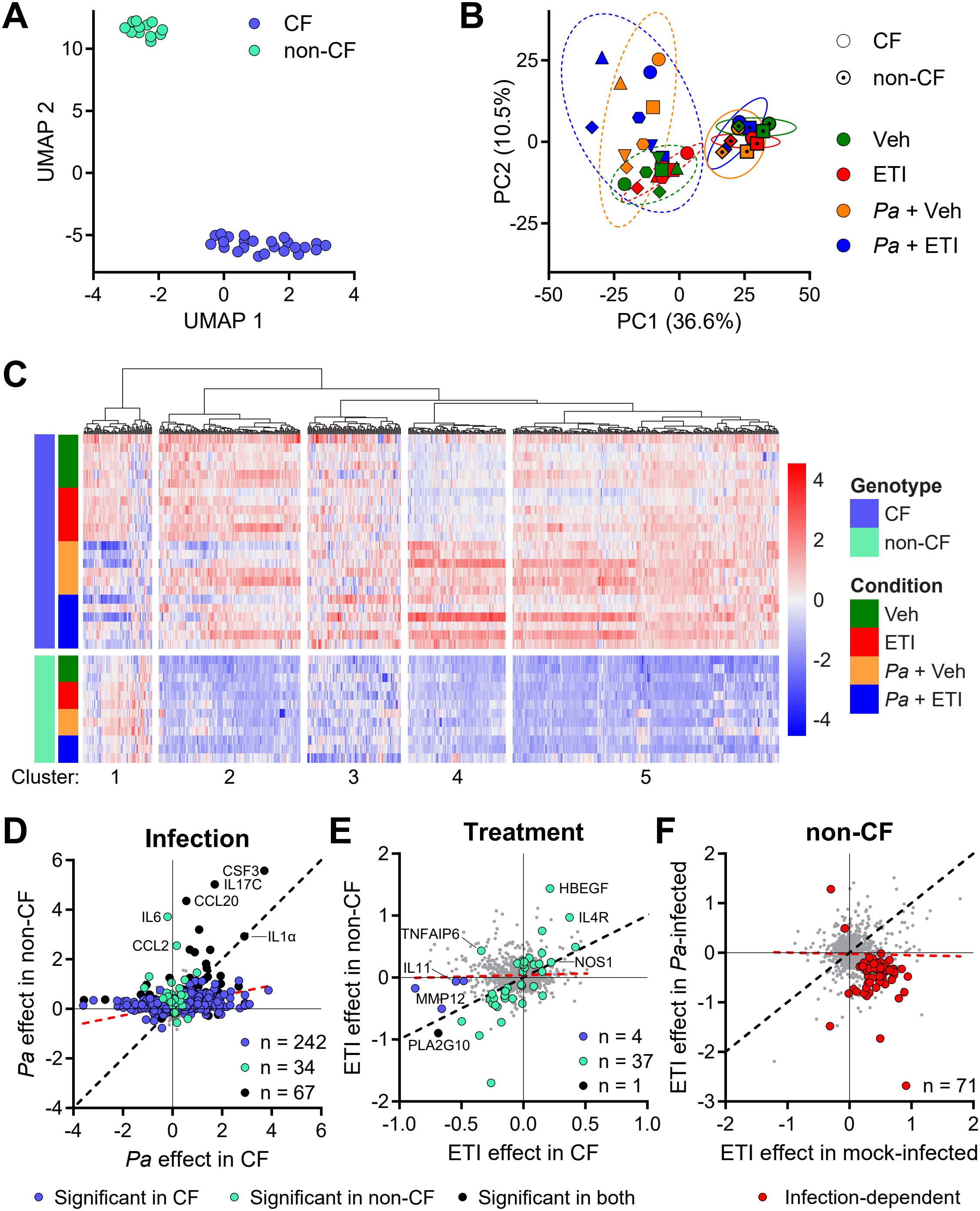
Epithelial secretome signature across genotype-, infection-, and ETI-conditions. Olink proteomic profiling was performed on basolateral media collected at 72 h from CF (N = 6 donors) and non-CF (N = 3 donors) epithelial cultures under conditions of ± *Pa* infection and ± ETI intervention. **A)** UMAP visualization of Olink proteomic profiles illustrating global proteomic variation between CF and non-CF samples under all conditions. **B)** PCA of CF and non-CF samples by experimental condition. **C)** Hierarchical heatmap of scaled protein expression across all conditions. Hierarchical clustering was performed using Euclidean distance with Ward’s D2 linkage. **D and E)** Comparison of **D)** infection- and **E)** ETI-associated basolateral proteomic responses in CF and non-CF cultures. Each point represents one protein, plotted according to its effect size (ΔNPX). Statistical significance was determined by linear mixed effect model with donor as a random effect. **F)** Comparison of ETI response in non-CF cultures under mock- and *Pa*-infected conditions. The black dashed line denotes equivalent effect sizes between groups, whereas the red dashed line represents the observed linear regression fit.

**Figure 5.**
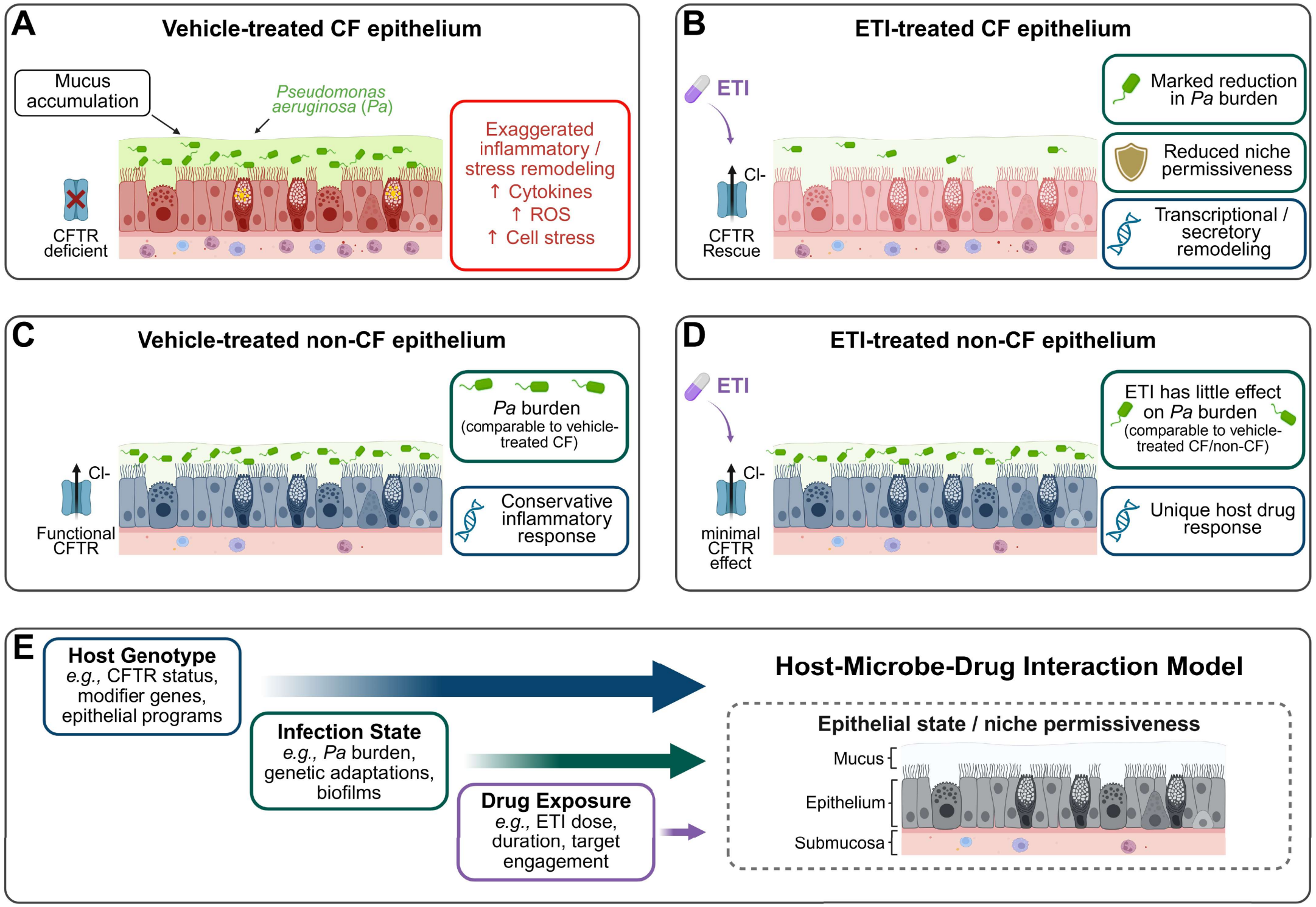
Integrated model of host-microbe-drug interactions during persistent airway infection. **A)** Vehicle-treated CF epithelium supports a persistent *Pa* niche with inflammatory and stress remodeling. **B)** ETI-treated CF epithelium undergoes CFTR rescue plus transcriptional and secretory remodeling that reduces niche permissiveness and lowers *Pa* burden. **C)** Non-CF epithelium occupies a distinct baseline host state with **D)** no comparable ETI-mediated reduction in *Pa* burden. **E)** Summary interaction model in which host genotype, infection state, and drug exposure jointly define bacterial outcome.

Hierarchical clustering identified coordinated proteomic changes involving innate immune signaling, epithelial host defense, and inflammatory regulation (**Figure 4C**, Supplemental Table 3C). Clusters 1, 4, and 5 were distinguished by infection-responsive elements, including NF-κB- and interferon-associated regulation, IL-1/IL-6/IL-17-associated epithelial activation, myeloid recruitment, complement-related signaling, and tissue remodeling processes. Clusters 2 and 3 were more strongly associated with genotype, including regulators of cytoskeletal organization, growth factor signaling, and transcriptional regulation.

Comparison of infection-associated proteomic responses demonstrated that CF cultures mounted a more robust response to *Pa* infection than non-CF cultures, with 309 significantly infection-responsive proteins identified in CF compared with 101 in non-CF cultures (**Figure 4D**, Supplemental Table 3D and E). CF epithelia largely showed responses that were also activated or repressed in non-CF cells, while exhibiting greater amplitude and a larger number of significantly altered proteins.

Although ETI selectively reduced apical bacterial burden and *Pa* growth in conditioned basolateral media in CF cultures (**Figure 1C-G**), ETI treatment produced relatively limited global remodeling of the CF secreted proteome (**Figure 4E**). Only five proteins were significantly responsive to ETI in CF cultures, compared with 38 in non-CF cultures. The ETI-responsive proteins identified in CF included IL-11, MMP12, PLA2G10, NPPC, and AMIGO2, suggesting selective remodeling of pathways linked to epithelial repair, lipid signaling, and survival rather than broad normalization of the infection response. Interestingly, the greater number of ETI-responsive proteins in non-CF cultures suggests that the proteomic effects of ETI were not simply determined by the rescue of CFTR dysfunction and may reflect off-target genotype- and context-dependent regulation of epithelial secretory pathways. Further, ETI intervention in non-CF cultures resulted in significant infection-dependent proteomic changes, which were not observed in CF (**Figure 4F**, Supplemental Figure 5C), indicating that the effects of ETI treatment were shaped not only by genotype but under certain conditions by the presence of bacterial challenge in non-CF cultures.

## DISCUSSION

Despite transformative advances in CF care, respiratory disease remains the leading driver of hospitalization and mortality among pwCF, with persistent and recurrent bacterial infection continuing to drive progressive airway damage. HEMTs have markedly improved CFTR function, clinical outcomes, and quality of life for pwCF; however, they do not reliably eradicate established airway infections or fully restore the airway milieu to a non-CF state.[28, 37, 49] Thus, understanding relevant post-modulator changes is essential for determining why bacterial pathogens persist and identifying complementary strategies to reestablish a healthy airway environment.[50] To address this need, we establish a 72h persistent primary human airway epithelial co-culture model that captures stable live *Pa* infection, epithelial adaptation, and ETI intervention in a single host-microbe-drug system (**Figure 1A and 1B**).

A key functional observation of this study is that ETI selectively reduces *Pa* burden in CF, but not non-CF, airway epithelia (**Figure 1C-D**). Because this model lacks cough- or mucociliary-mediated physical clearance, and because ETI has no established direct antibacterial activity against *Pa*[31], the reduced apical burden is best interpreted as a shift in epithelial-controlled niche permissiveness at the airway surface. The conditioned media experiments extend this conclusion by showing that infection and ETI remodel epithelial basolateral secretions in a genotype-dependent manner that can alter *Pa* growth outside the epithelial surface (**Figure 1E-G**). These data do not identify a single causal soluble factor, but they provide functional evidence linking CFTR rescue, epithelial secretory remodeling, and bacterial persistence.

Transcriptomic profiling further suggests that ETI effects extend beyond rescue of CFTR epithelial ion transport and that the magnitude of ETI effects can be influenced by microbial context. In CF cultures, ETI induced a modest epithelial transcriptional program characterized by metabolic reprogramming, mitochondrion organization, reduced inflammatory signaling, and lower expression of genes involved in ECM remodeling and tissue injury. The transcriptional changes observed in our study are consistent with clinical observations, and a recent study reporting that ETI-induced gene expression changes are associated with decreased inflammation, reduced matrix metalloproteinase expression, and protection against bacterial infection in HBE cultures.[51, 52] The effect of ETI on major metabolic pathways, including carbohydrate, amino acid, lipid, and nucleotide metabolism is notable since it may have far-reaching consequences beyond the airways, and may provide insight into emerging cardiometabolic complications in pwCF post-ETI.[53]

The proteomic data extends this framework by showing that CF epithelia retain a disease-associated secretory signature that is apparent at baseline and persists following infection and ETI treatment (**Figure 4**). The CF-associated proteomic phenotype is not limited to an exaggerated response to infection but instead reflects a broader alteration in epithelial secretory state compared to non-CF. The persistence of this proteomic signature after ETI treatment further indicates that restoration of CFTR function does not uniformly reconstitute a non-CF secretory state. ETI produced more selective secretome changes and did not normalize CF inflammatory priming or infection-induced remodeling. IL-11 was singled out as ETI-responsive exclusively in CF cultures (FDR=6.67×10^-4^) but was not significantly altered by infection (FDR=0.853), indicating a treatment-specific effect that was restricted to the CF background (**Figure 4E** and Supplemental Table 3D and E). As a member of the IL-6 cytokine family, IL-11 has been increasingly implicated in chronic inflammatory and fibrotic disease processes, including altered tissue remodeling.[54–56] The reduction of IL-11 following ETI treatment therefore suggests that ETI selectively modulates epithelial remodeling and repair pathways rather than broadly reversing infection-associated proteomic changes. In this context, ETI may shift the CF airway toward a less permissive state for *Pa* while leaving key components of the host-microbe equilibrium intact. More complete restoration of airway homeostasis may consequently require additional or prolonged therapeutic intervention directed at persistent inflammatory, remodeling, or microbial niche factors.

It is noteworthy that ETI exerted more extensive proteomic effects in non-CF epithelia, influencing pathways related to metabolism, protein regulation, and cell survival (**Figure 4E**, Supplemental Table 3E). The presence of these effects in non-CF cells is paradoxical and suggests that CFTR modulators may engage CFTR-dependent and CFTR-independent off-target signaling networks, with the resulting effects shaped by the cellular and inflammatory context. This observation warrants cautious interpretation, but it reinforces the broader point that host-directed therapies can have context-dependent consequences that are revealed only when host genotype, infection state, and drug exposure are considered together. Further investigation is warranted, particularly given the continued expansion of the use of these therapies across CFTR-related disease contexts.[57]

Together, these findings support an integrated model in which ETI restores critical components of epithelial ion transport and mucus homeostasis in CF, while reducing epithelial niche permissiveness for *Pa*. Nevertheless, ETI does not fully reverse the downstream consequences of baseline and infection-induced inflammation and tissue remodeling, leaving the maladapted airway microenvironment only partially restored (**Figure 5A and B**). In non-CF cells, functional CFTR maintains baseline epithelial homeostasis; consequently, ETI treatment minimally perturbed the apical niche permissiveness and did not reduce bacterial burden (**Figure 5C and D**). Although ETI produced a more substantial proteomic remodeling in non-CF cells than CF cells, these changes did not confer a functional improvement in infection control. Overall, host genotype, infection status, and drug exposure each independently shape the epithelial niche, and their combined effects ultimately determine the host response and whether the airway environment favors bacterial persistence (**Figure 5E**).

This study has several limitations. The in vitro model enables controlled dissection of epithelial-bacterial interactions, but it does not capture immune cell contributions, microbiome diversity, and mechanical clearance mechanisms present in vivo. Variability among donors, particularly among CF samples, introduces heterogeneity that may influence observed responses. In addition, this study used a single laboratory strain of *Pa*. Laboratory strains provide useful experimental consistency, but they may not capture the extensive phenotypic diversity exhibited by clinical isolates.

In conclusion, this work demonstrates that ETI-mediated CFTR correction promotes a less permissive epithelial environment for *Pa* through indirect, host-driven mechanisms, while key aspects of infection-responsive signaling persist. These findings provide novel, holistic, host level insight into the reduced but persistent bacterial burden observed clinically and support adjunctive strategies targeting both epithelial repair and persistent microbial adaptation in pwCF receiving HEMT.

## SUPPORTING INFORMATION

**Supplemental Figure 1.**
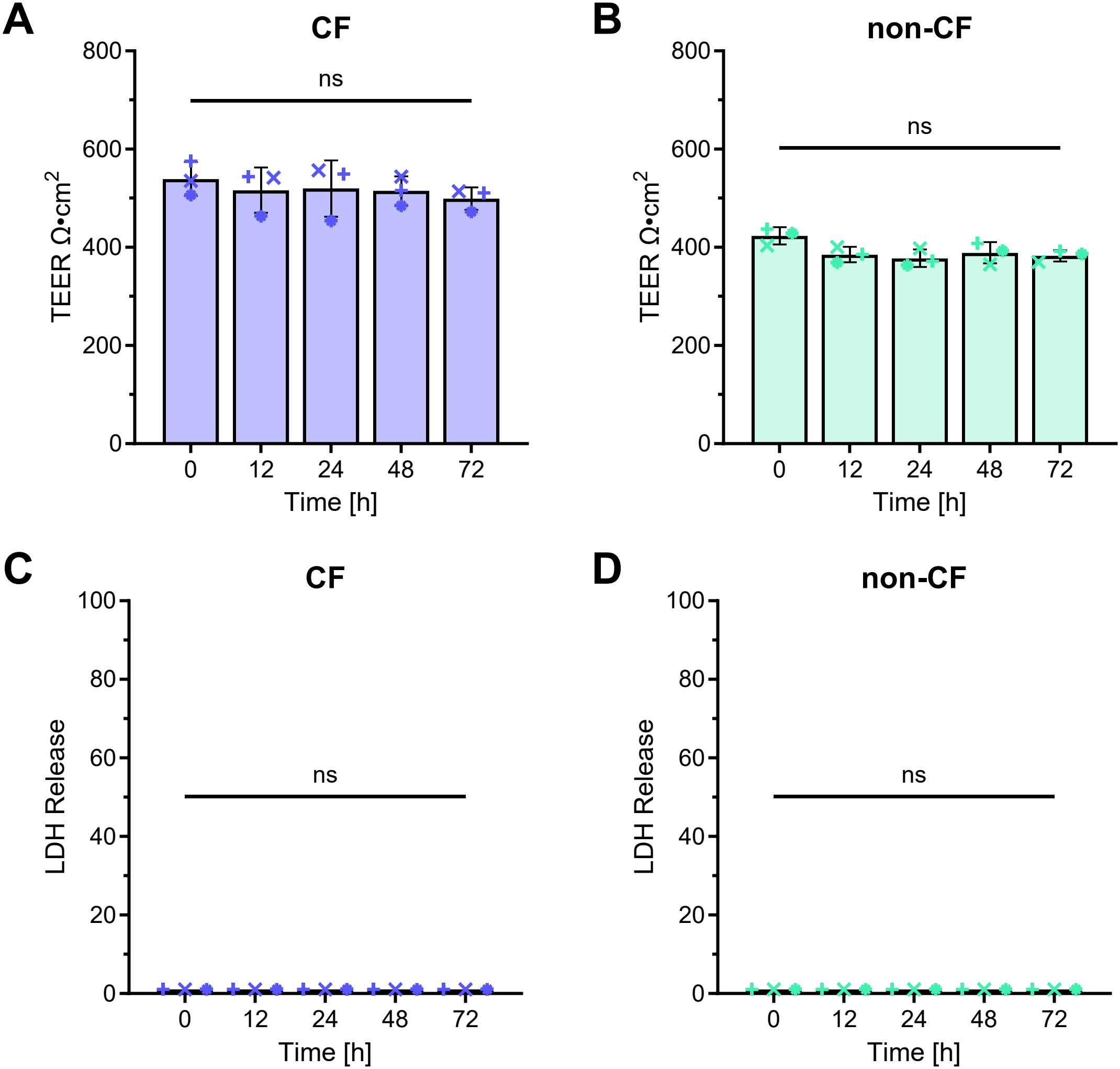
Epithelial barrier integrity and viability in mPAO1 co-culture infection. A and **B)** Transepithelial electrical resistance (TEER; barrier integrity) and **C and D)** LDH release in infected, untreated **A and C)** CF and **B and D)** non-CF primary HBE cultures over time. N = 3 donors. Statistical differences were determined by one-way ANOVA with Tukey correction. ns = not significant.

**Supplemental Figure 2.**
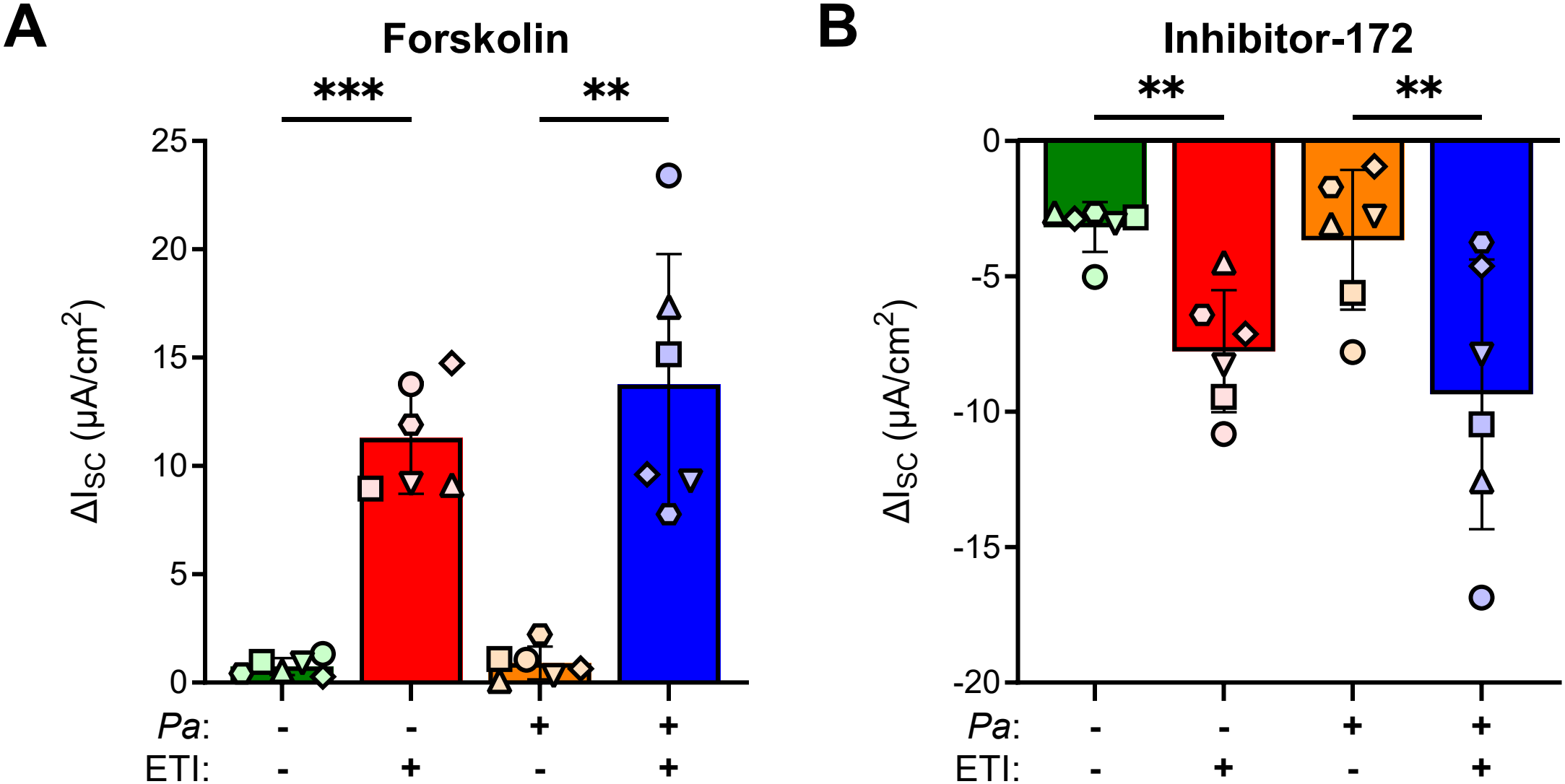
CFTR rescue post-ETI treatment in CF cultures. Ussing chamber analyses confirming rescue of CFTR function in mock-infected and *Pa*-infected CF cultures. Short-circuit current (ISc) measurements in response to **A)** Forskolin, which activates CFTR by increasing cyclic adenosine monophosphate (cAMP) levels and **B)** Inhibitor 172 (I-172), which specifically inhibits the CFTR channel. Results are presented as average donor response ± SD (N = 6 donors, n = 2-4 / donor). Statistical significance was determined by two-tailed paired Student’s *t*-test. \*\**p*≤0.01; \*\*\**p*≤0.001.

**Supplemental Figure 3.**
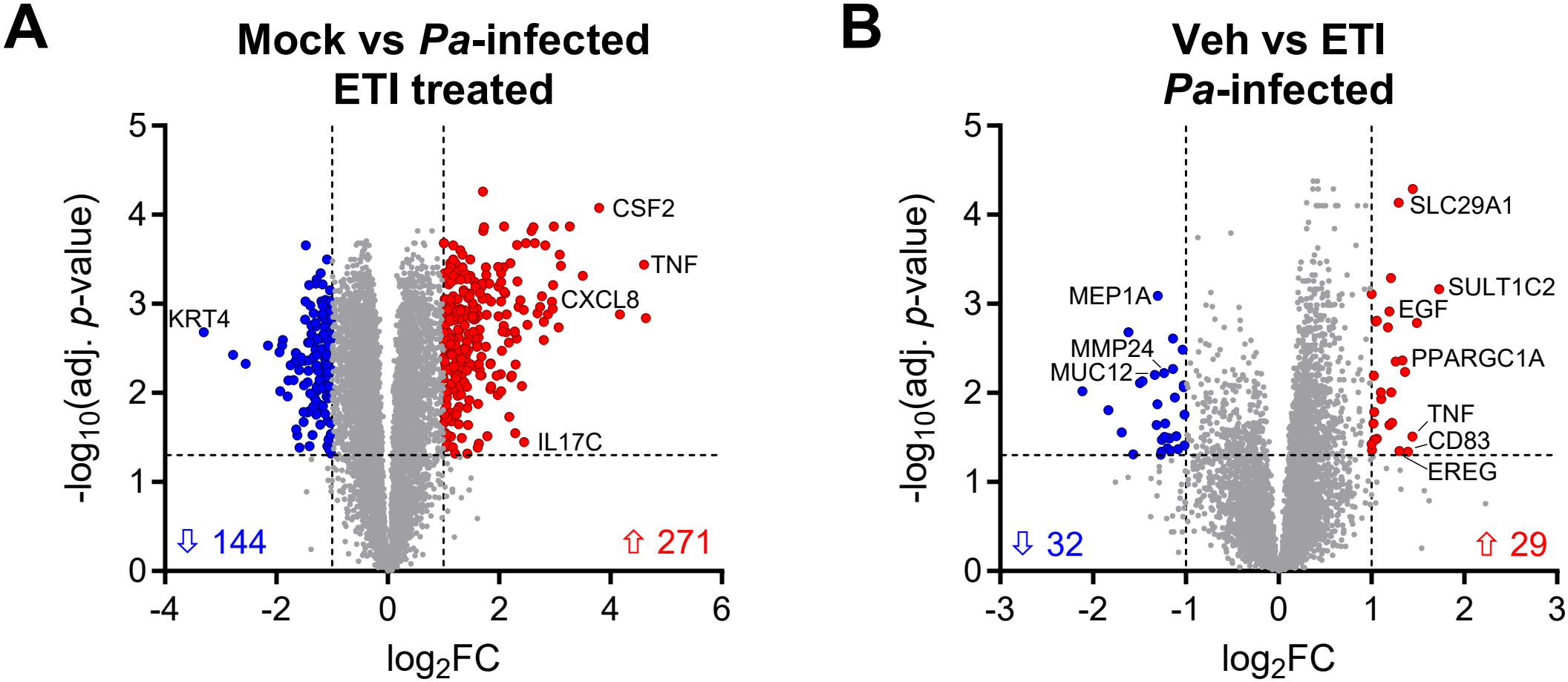
Impact of both bacterial infection and ETI treatment on primary CF cell gene expression. **A)** Volcano plot of infection-induced DEGs in ETI-treated CF cultures. B) Volcano plot of ETI-inducted DEGs in *Pa*-infected cultures. Significant upregulated (red) and downregulated (blue) protein-coding genes are highlighted.

**Supplemental Figure 4.**
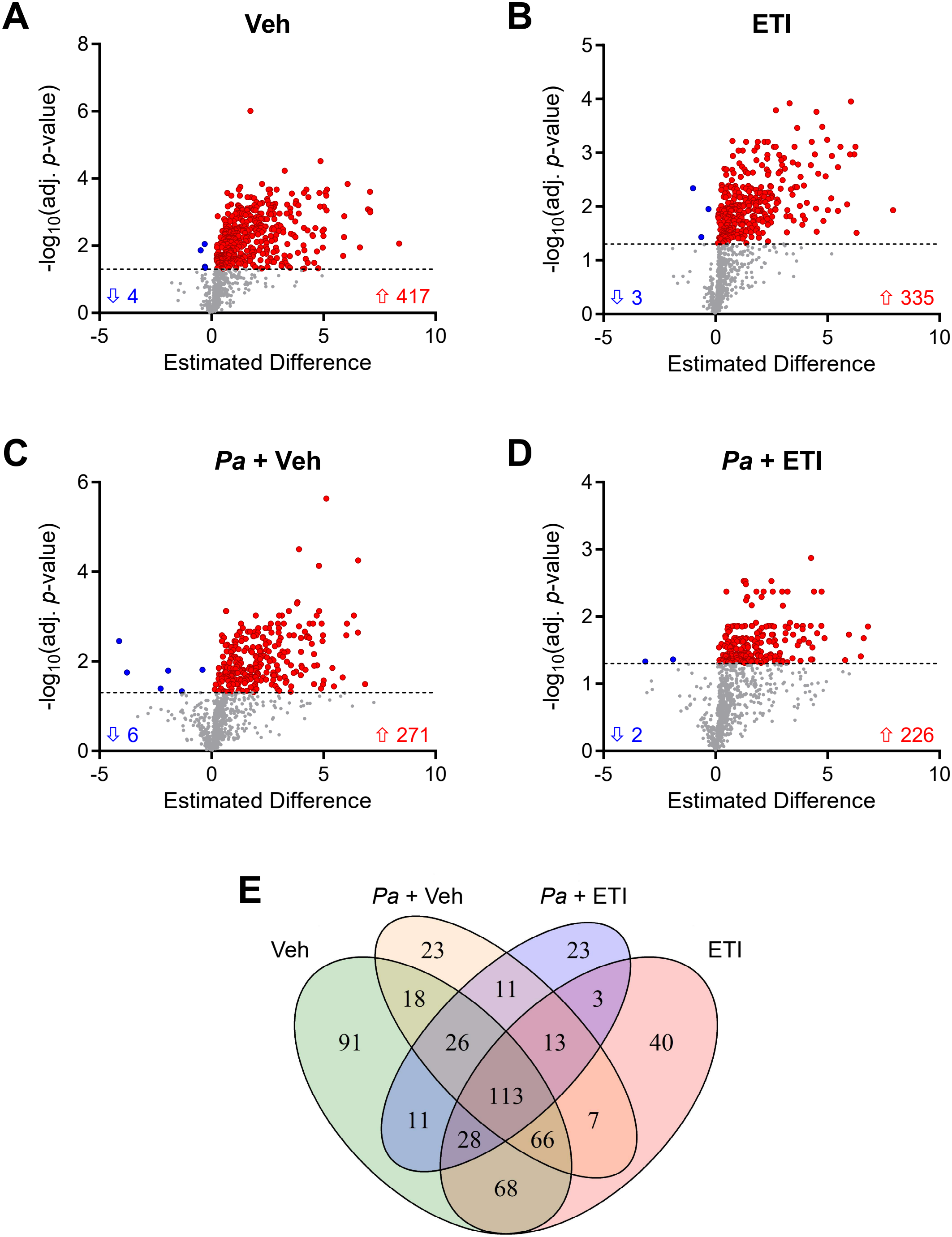
The CF secretome is distinct from non-CF and indicates an elevated cellular stress state and hyperinflammation. Comparison of measured proteins between CF and non-CF across conditions. **A-D)** Olink volcano plots depicting modeled effect size (ΔNPX) using condition-specific differential protein analysis between conditioned basolateral media collected from CF and non-CF cultures. **A)** uninfected, vehicle-treated; **B)** uninfected, ETI-treated; **C)** *Pa*-infected, vehicle-treated; and **D)** *Pa*-infected, ETI-treated. **E)** Venn diagram showing overlap of significant differential proteins from A-D between CF and non-CF across experimental conditions.

**Supplemental Figure 5.**
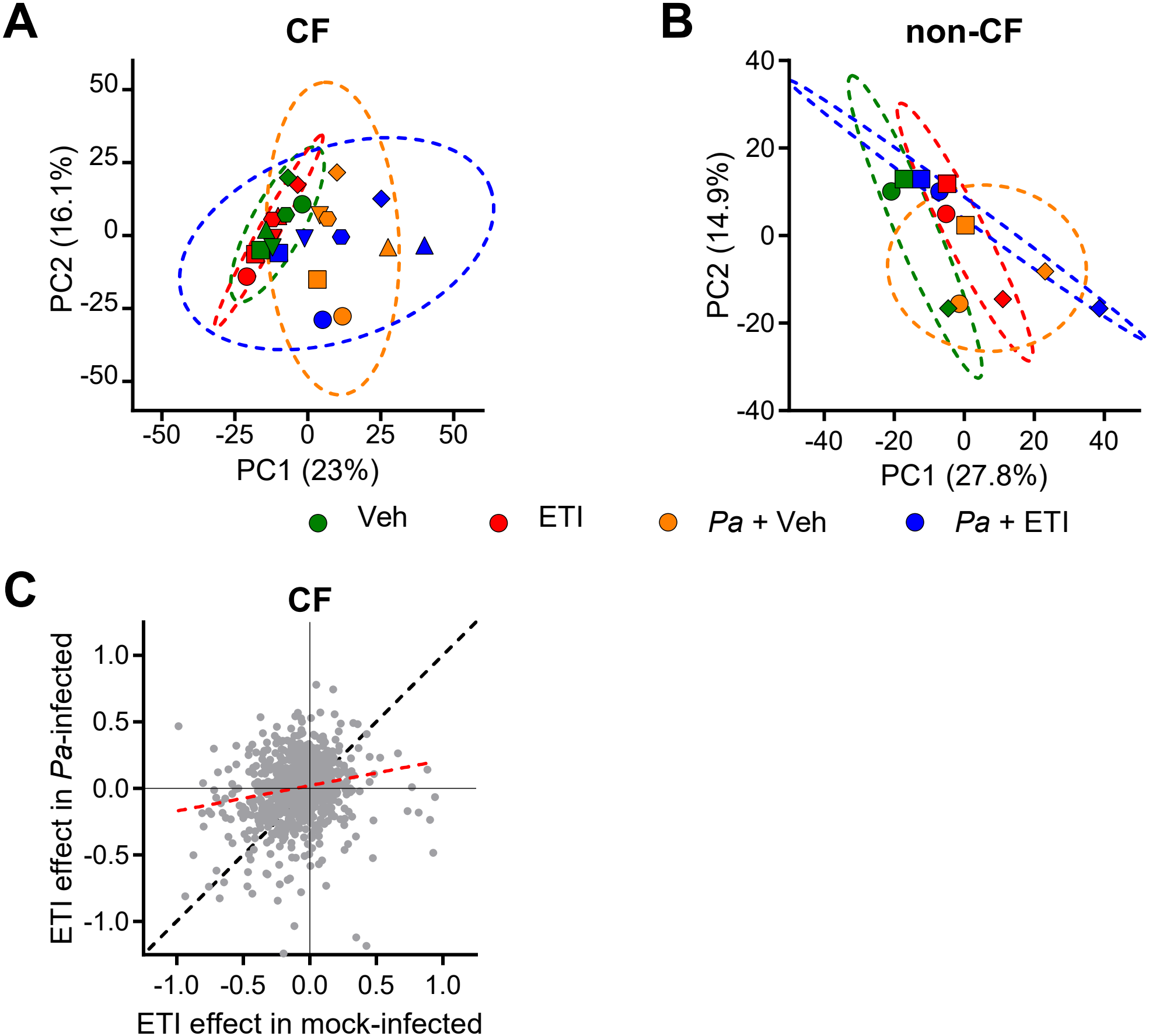
Within genotype secretome comparisons. Principal component analysis within **A)** CF and **B)** non-CF. **C)** Comparison of ETI responses in CF cultures under mock- and *Pa*–infected conditions.

**Supplemental Table 1A:** Bulk RNA sequencing TPM dataset

**Supplemental Table 1B:** Gene clusters identified using hierarchical clustering analysis

**Supplemental Table 1C:** DEGs in response to bacterial infection

**Supplemental Table 1D:** DEGs due to bacterial infection in presence of ETI

**Supplemental Table 1E:** Biological pathways altered in response to bacterial infection

**Supplemental Table 2A:** DEGs in response to ETI treatment

**Supplemental Table 2B:** Genes associated with innate immune response upregulated due to ETI treatment

**Supplemental Table 2C:** DEGs due to ETI treatment in presence of bacterial infection

**Supplemental Table 2D:** Biological pathways altered in response to ETI treatment

**Supplemental Table 3A:** Olink protein-expression dataset **Supplemental Table 3B:** Olink linear mixed effect full model **Supplemental Table 3C:** Olink heatmap clusters

**Supplemental Table 3D:** Olink linear mixed effect model in CF samples

**Supplemental Table 3E:** Olink linear mixed effect model in non-CF samples

## MATERIALS AND METHODS

### Cell Culture

Primary HBE cells from homozygous F508del CFTR donors (CF) expanded using conditionally reprogrammed cell (CRC) methods[58, 59] and healthy donor (non-CF) cells were obtained from the University of North Carolina AirwayBio core. The core follows IRB-approved procedure to obtain tissues from excised lungs; isolated de-identified airway epithelial cells are assigned a code and provided to the laboratory without any personal identifying information. Passage 3 cells were seeded on collagen-coated 12 mm Millicell cell culture inserts (Millipore, Burlington, MA, USA), differentiated, and maintained at air-liquid interface (ALI) in a modified Lonza differentiation medium (1:1 ratio of BEBM (Lonza, Walkersville, MD, USA) and DMEM (Thermo Fisher Scientific, Waltham, MA, USA) plus BEGM SingleQuots (Lonza)) for at least 28 days as previously described.[31, 60, 61] Cultures were maintained under standard cell culture conditions with apical surface PBS washes and fresh basolateral media replacement three times/week.

### Bacterial Culture

*Pseudomonas aeruginosa* reference strain mPAO1 [62] was used for all experiments. *Pa* was cultured under standard laboratory conditions in lysogeny broth (LB; Fisher Scientific) or maintained on LB agar plates (1.5% agar) with overnight incubation at 37°C in ambient air. For experiments, a single colony from a fresh streak plate was inoculated into LB broth and grown overnight at 37°C with shaking at 250 rpm. The following morning, overnight cultures were subcultured into fresh LB and grown to mid-exponential phase. Subcultures were washed twice with PBS and resuspended to a final experimental inoculum of 1x10^3^ colony forming units (CFU).

To test epithelial secreted growth restriction, conditioned basolateral medium collected from HBE cultures at 72 hpi was used as the sole growth medium for subsequent *Pa* growth. Briefly, 100 μL of sterile conditioned basolateral media from 3 independent cultures were inoculated in technical duplicate with 10^3^ CFU of mPAO1 and incubated for 18 h at 37°C with orbital shaking. At 18 h optical density at 600 nm was measured (Tecan Infinite 200 PRO plate reader) to assess bacterial growth across conditions. Average bacterial growth was modeled using a linear mixed effect model in R (v4.5.2) and Tukey correction for multiple comparisons.

### Bacteria-Epithelia Co-Culture Model

At least 7 days before *Pa* infection, cultures were washed and switched to antibiotic-free medium and not washed again to allow accumulation of an apical mucus layer. *Pa* inoculum was prepared and 10^3^ CFU in 10 μL of PBS was applied apically to the center of each HBE culture. After an acute infection period (12 hours post infection (hpi)), tobramycin (58 μg/mL) was added to the basolateral medium. At 24 hpi, the basolateral medium containing tobramycin was completely removed and replaced with fresh antibiotic-free medium containing either vehicle control (DMSO) or the ETI drug cocktail, consisting of elexacaftor (VX-445; 3 μM), tezacaftor (VX-661; 10 μM), and ivacaftor (VX-770; 1 μM) (Vertex Pharmaceuticals). At the end of the persistent infection period (72 hpi), the apical surface was gently washed twice with 100 μL of PBS for serial dilution and CFU plating of recovered bacteria. Epithelial barrier integrity was assessed by measuring transepithelial electrical resistance (TEER) using an EVOM2 voltohmmeter (Millipore). Basolateral media was collected to confirm no basolateral bacterial dissemination, before being cryopreserved for future bacterial growth analysis and proteomics. The epithelial inserts were utilized for specific endpoints as described.

### Ussing Analysis

CF HBE cultures were mounted in Krebs-bicarbonate-Ringer (KBR) buffer in Ussing chambers (Physiologic Instruments) with circulating 95% O_2_ / 5% CO_2_ to measure epithelial ion transport as described previously.[63] Prior to CFTR activation, Amiloride (Amil; 100 µM) was added to block the activity of the epithelial sodium channel (ENaC). Activity of the CFTR channel was measured by acute addition of Forskolin (Fsk; 10 µM), followed by addition of CFTR inhibitor 172 (I-172; 10 µM) to verify specificity of CFTR function. Data were collected using Acquire and Analysis software (Physiologic Instruments).

### RNA Sequencing

Total RNA was isolated from HBE cultures (N = 6 CF donors in duplicate/condition) using the RNeasy Mini Kit (Qiagen) following the manufacturer’s protocol. RNA was quantified by qubit assay (Thermo Fisher Scientific), purity was determined by Nanodrop 8000 spectrophotometer (Thermo Fisher Scientific), and the quality was assessed using Tapestation analysis (Agilent Technologies). Purified total RNA submitted to Azenta LifeSciences (South Plainfield, NJ) for polyA capture library preparation followed by bulk mRNA-sequencing. Raw sequence reads were mapped to the current human reference genome, GRCh38, with gene annotation from Gencode v46 using the STAR aligner.[64] Gene expression estimates in transcript per million (TPM) mapped reads, and counts were derived from aligned BAM files with StringTie.[65] Gene expression values from duplicated samples were averaged before used as inputs for subsequent analyses.

Differential expression (DE) analyses were performed using the dream function from the Bioconductor R package, *variance Partition* and linear mixed-effect models with donor code as the random-effect factor.[66] Significant DEGs were defined as protein-coding genes with an average log_2_expression > 0, adjusted *p*-value ≤ 0.05, and |log_2_FC| ≥ 1. Principal Component Analyses (PCA) from TPM values were performed using the R package *ade4*.[67] Hierarchical clustering heatmaps were generated using the Bioconductor R package *Complex Heatmap*[68], and various plots were made with the R package *ggplot2*.[69] Pre-ranked gene set enrichment analysis (GSEA) were performed with log_2_FC ranks of all tested protein-coding genes against gene set collections from Gene Ontology Biological Processes, plus custom sets derived from literature, using the Bioconductor R package fgsea.[70]

### Olink Proteomics and Analysis

Protein abundance in basolateral media was quantified using the Olink Reveal proximity extension assay with next-generation sequencing readout (Thermo Fisher Scientific) according to the manufacturer’s instructions. The Olink Reveal mid-plex panel quantifies 1,034 analytes, which includes 100% of top-level Reactome biological pathways and > 500 inflammatory biomarkers. In brief, cryopreserved basolateral media collected at 72 hpi from N = 6 CF donors and N = 3 non-CF donors in duplicate (n = 2/condition) were thawed on ice and randomized across the plate to minimize batch effects. In the UNC Respiratory TRACTS core, samples were incubated with paired oligonucleotide-labeled antibody probes, and target binding was converted into a sequencing library through proximity-dependent extension. The resulting sequencing library was quality controlled by Qubit and TapeStation (Thermo) analysis, then sequenced at SeqCenter (Pittsburgh, PA) on a NextSeq 2000 P4 50-cycle flow cell. Resulting sequence counts were processed using the manufacturer’s recommended analysis pipeline to generate log_2_ scale normalized protein expression (NPX) values. Five samples were excluded as statistical outliers and technical duplicate samples were averaged prior to downstream analysis. Differential protein abundance between groups was further analyzed in R (v5.4.2) using the Olink Analyze package and using appropriate statistical tests with correction for multiple comparisons and inclusion of donor as a random effect where applicable.

## Data Availability

The raw sequence data generated in this study have been deposited in the NCBI Sequence Read Archive under BioProject accession number PRJNA1533995.

## FUNDING

This research was supported by the Cystic Fibrosis Foundation (CFF) through grant awards GENTZS24P0 to M.G. and WOLFGA19G0 to M.C.W., as well as CFF Research Development Program awards ESTHER24R0 and BOUCHE19R0. M.A.G. was supported by an NHLBI fellowship (T32HL166141). Additional support was provided by the NIH NIDDK funded Cystic Fibrosis Research and Translation Center (P30DK065988).

## COMPETING INTERESTS

The authors have declared that no competing interests exist.

## ACKNOWLEDGMENTS

We thank Scott H. Randell and the University of North Carolina AirwayBio core for primary human airway epithelial cells and Susan Boyles for support and training. We acknowledge the use of BioRender in designing schematics and graphics used in our figures.

## Notes

### Competing Interest Statement

The authors have declared no competing interest.

